# Skatole-guided oviposition in gravid *Anopheles stephensi* requires Obp13 but not the antennae and maxillary palps

**DOI:** 10.64898/2026.12.13.773691

**Authors:** John Agbetsi, Samanthrika Wickramarathne, Jiannong Xu

## Abstract

Selecting appropriate oviposition sites is a pivotal behavioral determinant of mosquito population dynamics and vector-borne disease transmission. Gravid females rely on chemical cues from aquatic habitats to identify sites suitable for larval development; yet the molecular and sensory mechanisms underlying oviposition cue detection remain incompletely understood. Here, we identified odorant-binding protein Obp13 as a critical, non-redundant mediator of skatole-driven oviposition in gravid *Anopheles stephensi*. In a two-choice oviposition assay, gravid females exhibited a robust preference for water supplemented with 0.1 μM skatole over control water. Strikingly, surgical ablation of both antennae and maxillary palps did not eliminate this preference, indicating that canonical olfactory organs are necessary for skatole-guided oviposition behavior. RNA interference-mediated knockdown of *Obp13* abolished skatole preference, whereas dsGFP-treated controls maintained skatole preference. Importantly, dsGFP-injected mosquitoes with ablated antennae and maxillary palps retained full-scale skatole preference, while *Obp13*-knockdown females, regardless of ablation status, consistently failed to discriminate skatole from control water. AlphaFold2-predicted structural modeling, combined with molecular docking simulations, revealed a well-defined ligand-binding cavity in Obp13 capable of accommodating both indole and its 3-methyl derivative, skatole, with high predicted binding affinity and favorable energetics. Together, these results establish Obp13 as an essential, peripheral chemosensory determinant of skatole perception, which functions independently of antennae and maxillary palps during oviposition site selection in gravid *An. stephensi*.

## Introduction

Mosquito-borne diseases, such as malaria, dengue fever, Zika virus infection, chikungunya, and West Nile virus infection, pose significant public health challenges worldwide. Among the ecological determinants of disease transmission, vector population density is a pivotal factor governing both the intensity and spatial extent of pathogen spread. Mosquito population size, in turn, is strongly influenced by the availability and quality of larval developmental habitats. Oviposition site selection thus represents a critical behavioral determinant of vector reproductive success and, consequently, population persistence. Gravid females select breeding sites based on multimodal sensory cues: chemical signals (e.g., organic matter decomposition products and microbial metabolites), physical parameters (e.g., water turbidity, shade cover, and container morphology), and broader ecological features (e.g., proximity to human settlements and vegetation structure) (Bentley and Day, 1989;Day, 2016;Mwingira et al., 2020).

Indole and 3-methylindole (skatole) are aromatic semiochemicals ubiquitously present in natural and anthropogenic mosquito breeding sites (Afify and Galizia, 2015;Eneh et al., 2016). These compounds are detected with high specificity by odorant receptors: Or2 mediates indole detection, whereas Or10 perceives skatole, which are conserved across different lineages (Hughes et al., 2010;Bohbot et al., 2011;Bohbot and Pitts, 2015;Pitts et al., 2021;Ruel et al., 2021;Arbel et al., 2026). Odorant-binding proteins (Obps) facilitate olfactory perception by solubilizing hydrophobic odorants and transporting them through the sensillum lymph to cognate receptors (Rihani et al., 2021). In *Culex quinquefasciatus*, Obp1 has been implicated in indole recognition (Pelletier et al., 2010) and Obp2 shows high affinity for skatole (Yin et al., 2015). In *Anopheles gambiae*, Obp1 and Obp4 act synergistically in indole perception (Biessmann et al., 2010;Davrazou et al., 2011;Qiao et al., 2011;Mam et al., 2023).

Behavioral studies revealed species-specific responses to these compounds: indole elicited oviposition avoidance in *An. gambiae* (Eneh et al., 2016) but promoted oviposition in *An. stephensi* (Agbetsi and Xu, 2026). Skatole functions as a robust oviposition cue for *Cx. quinquefasciatus* (Blackwell et al., 1993), *Ae. albopictus* (Allan and Kline, 1995) and *Aedes aegypti* (Baak-Baak et al., 2013), but not for *An. gambiae* (Eneh et al., 2016). Electrophysiological assays confirm that the antennae of both *An. gambiae* and *Cx. quinquefasciatus* exhibit dose-dependent electroantennographic (EAG) responses to indole and skatole (Blackwell et al., 1993;Blackwell and Johnson, 2000). In *An. gambiae,* RNA interference-mediated knockdown of *Obp1* significantly attenuates EAG responses to indole (Biessmann et al., 2010) and in *Cx. quinquefasciatus*, *Obp1* silencing reduced EAG responses to indole, skatole, and the mosquito oviposition pheromone (MOP) (Pelletier et al., 2010). However, the functional consequences of *Obp1* silencing on actual oviposition behavior remain unknown in both species. Collectively, these findings establish *Obp1* as essential for indole perception in the antennae of *An. gambiae* and *Cx. quinquefasciatus*, implicating antennal chemosensation in oviposition cue detection.

Notably, our recent work demonstrates that antennae and maxillary palps are required for indole-mediated oviposition preference in gravid *An. stephensi*: ablation of these appendages does not impair oviposition preference for indole-containing water (Agbetsi and Xu, 2026), suggesting the involvement of sensory structures other than the antennae and maxillary palps in chemosensory-guided oviposition. In addition, transcriptional comparison identified several *Obp* genes, including *Obp13*, *Obp25*, and *Obp71,* that are significantly more expressed in the legs than in the antennae and maxillary palps (AMP) of *An. stephensi* (Agbetsi and Xu, 2026), raising the possibility that the non-AMP appendages participate in oviposition cue perception. In the present study, we demonstrated that gravid *An. stephensi* exhibits robust preference for skatole as an oviposition cue, and that this preference persists following AMP ablation. Furthermore, RNAi-mediated silencing of *Obp13* diminished skatole preference in both intact and AMP-ablated gravid mosquitoes, whereas dsGFP-treated and AMP-ablated control individuals retained skatole preference. These results provide direct phenotypic evidence that Obp13 mediates skatole perception in sensory appendages distinct from the antennae and maxillary palps, thereby unveiling a previously uncharacterized peripheral chemosensory pathway underlying oviposition behavior in mosquitoes.

## Materials and Methods

### Mosquitoes

*An*. *stephensi* STE2 was acquired from the BEI MR4 repository. The mosquitoes were reared under controlled environmental conditions at 28°C and 80% relative humidity, with a 12-h light/12-h dark cycle. Adult mosquitoes were maintained on 10% sucrose for daily energy supply. Mosquitoes were blood-fed on mice for egg production. The mouse protocol was approved by the NMSU IACUC committee. The larval food consisted of brewer’s yeast and rodent food pellets at a 1:1 weight ratio.

### Oviposition activity index (OAI) assay on skatole

Oviposition responses to skatole were assessed using OAI assays as described previously (Agbetsi and Xu, 2026). Skatole was purchased from Sigma-Aldrich (Cat# M51458). Based on prior work in *Anopheles gambiae*, where skatole elicited dose-dependent oviposition responses at concentrations ranging from 0.01 to 1 ppm (0.076–7.6 µM) (Eneh et al., 2016). We chose 0.1 µM (0.013 ppm), the low end of the effective range, for testing in this study. In brief, 25-75 gravid female mosquitoes were introduced into a cage (100 cm L × 50 cm W × 50 cm H; total volume = 0.25 m³), which provided ample space for gravid females to choose freely between two egg-collection cups that were placed diagonally at opposite corners. Each cup contained 200 mL of either DI water (control) or 0.1 µM skatole solution. The cups remained in the cage overnight to induce oviposition. Eggs deposited on filter paper were enumerated under a stereomicroscope. OAI = (Ns − Nc)/(Ns + Nc), where Ns and Nc represent the total number of eggs laid in the skatole and control cups, respectively. An OAI of 0 indicates no preference; values > 0 indicate preference for skatole; values < 0 indicate preference for DI. Because OAI is a relative metric dependent on total egg output, robust inter-group comparisons require comparable baseline egg counts between two experimental groups. To ensure this, we evaluated average egg production per mosquito for each paired comparison shown in **Figure 1A-D** (see **Figure S1**). Normality of egg-count distributions was assessed using the Shapiro-Wilk test. All datasets met the assumption of normality except the dsObp13 group. Subsequent pairwise comparisons used unpaired Student’s *t*-tests for **Figure 1A, 1B**, and **1D**, and Welch’s *t-*test for **Figure 1C** (dsGFP vs. dsObp13), and found no statistically significant differences in mean egg counts per mosquito between any paired groups (*p* > 0.05). Thus, egg counts were deemed suitable for OAI calculation and comparative analysis. OAI values were then subjected to statistical evaluation.

**Figure 1.**
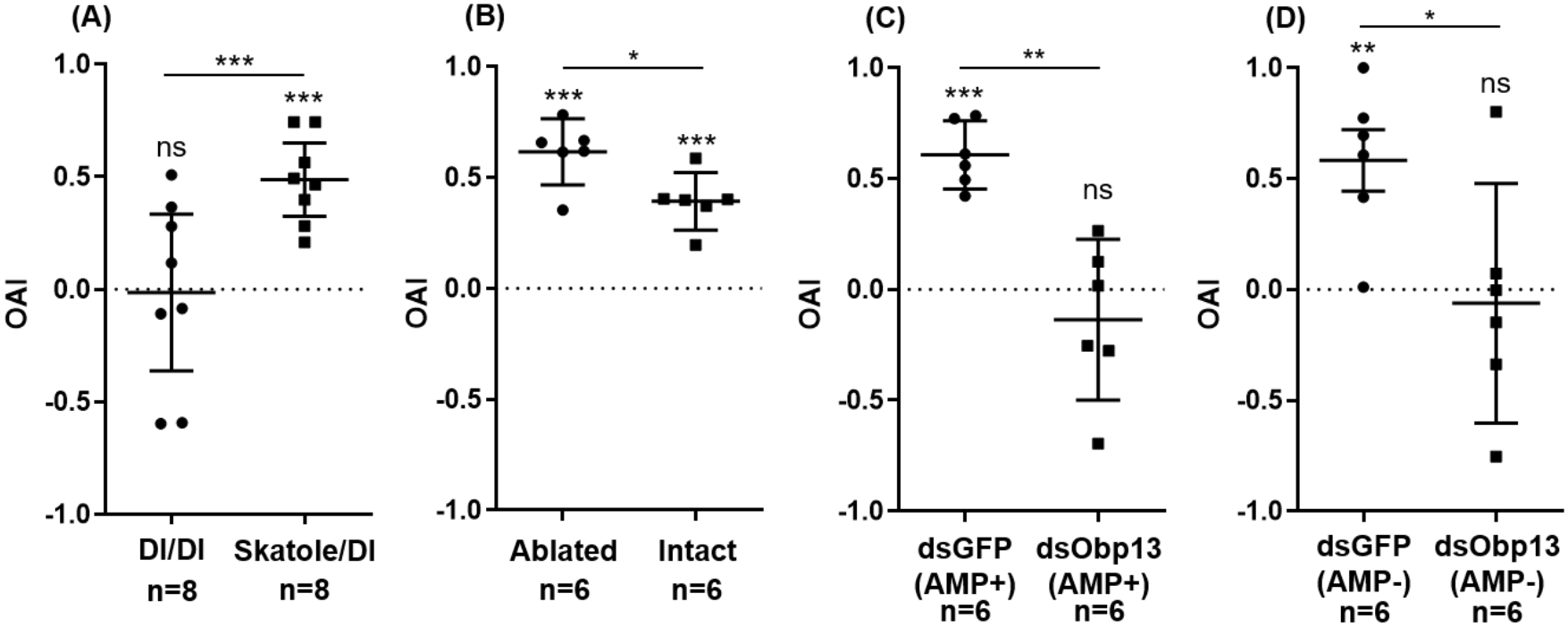
Oviposition responses to skatole. Oviposition activity index (OAI) was used to assess the response. Replicate numbers (n) are indicated below each treatment group on the x-axis, with individual data points representing OAI values from single assays. Horizontal bars denote mean ± 95% confidence interval. Statistical significance of skatole preference versus zero (no preference) was assessed using one-sample *t*-tests: ns (not significant), *p < 0.05, **p < 0.01, ***p < 0.001. OAI differences between paired groups were evaluated using Welch’s *t*-test, with asterisks above connecting lines indicating inter-group significance (*p < 0.05, **p < 0.01, ***p < 0.001). (A) OAI comparison between DI/DI control and Skatole/DI choice assays. (B) OAI in AMP-ablated versus intact gravid mosquitoes exposed to skatole. (C) OAI on skatole in dsGFP- versus dsObp13-treated mosquitoes with intact antennae and maxillary palps (AMP+). (D) OAI on skatole in dsGFP- versus dsObp13-treated mosquitoes following AMP ablation (AMP−).

The Shapiro–Wilk test confirmed normal distribution of OAI data across all assays. Accordingly, one-sample *t*-tests were used to determine whether mean OAI significantly deviated from zero (null hypothesis: no preference). Pairwise comparisons of mean OAI values between experimental groups (**Figure 1A-D**) were conducted using Welch’s *t*-test. All statistical analyses were performed using GraphPad Prism v11.1.0.

### Surgical ablation of antennae and maxillary palps

Surgical ablation of antennae and maxillary palps was performed on gravid females at 48 h post-blood meal (PBM), following a protocol we previously established (Agbetsi and Xu, 2026). Briefly, mosquitoes were cold-anesthetized on ice for 2-3 min, and then antennae and maxillary palps were carefully excised using ultrafine forceps under a stereomicroscope. Ablated individuals were subject to the OAI assay on skatole at 72 h PBM. Non-ablated, age- and cohort-matched gravid mosquitoes served as controls.

### *RNAi-mediated knockdown of* Obp13

The DNA fragment of the *Obp13* gene was amplified by PCR using gene-specific primers with T7 promoter sequences at the 5′ ends (**Table 1**). dsRNA was synthesized *in vitro* from purified PCR products using the MEGAscript T7 Transcription Kit (Thermo Fisher Scientific, Cat# AM1333). Template DNA was removed by DNase treatment with TURBO DNase (Invitrogen, Cat# AM1906), followed by RNA purification and quantification via Cubit. dsGFP served as the negative control. Adult females (2-3 days old) were randomly assigned to experimental or control groups and injected intrathoracically with ∼1.0 µg/µL dsObp13 or dsGFP (∼100 nL per mosquito). At 24 h post-injection, mosquitoes were provided a mouse blood meal; gravid females were collected at 72 h PBM for the OAI assay to assess skatole preference. Knockdown efficiency was confirmed by RT-qPCR using gene-specific primers (**Table 1**), as described previously (Agbetsi & Xu, 2026). To examine the structural association between *Obp13* and peripheral chemosensory organs, a set of dsRNA-treated mosquitoes underwent surgical ablation of antennae and maxillary palps at 48 h PBM, followed by OAI assessment at 72 h PBM. All experimental and control mosquitoes were drawn from the same cage to minimize variability.

**Table 1.**
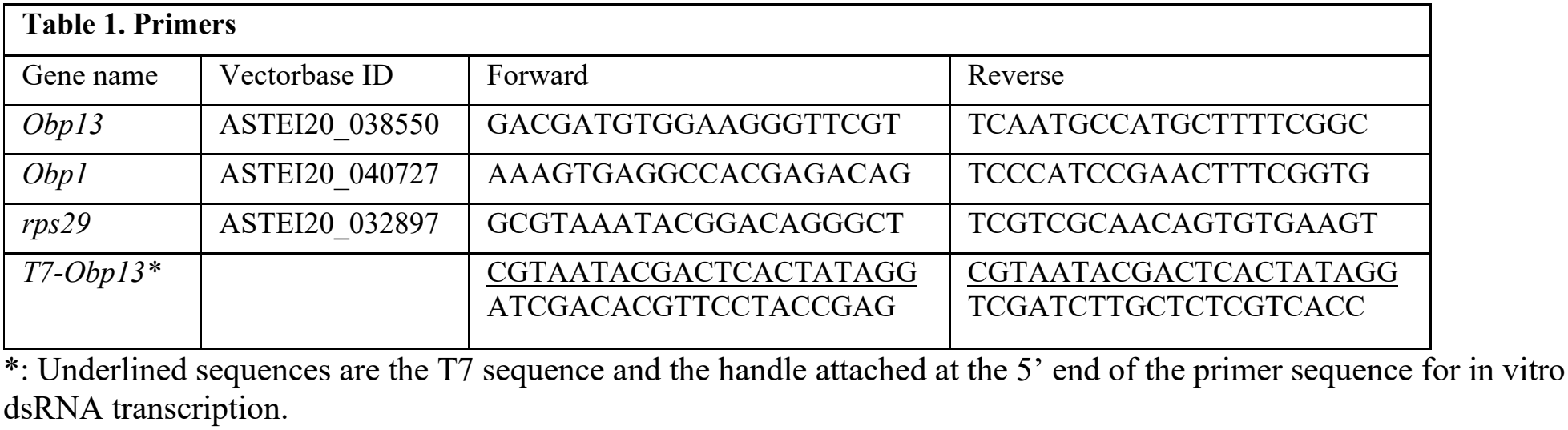
Primers.

### Structure prediction and molecular docking

Obp1 and Obp13 possess N-terminal signal peptides of 21 and 19 amino acid residues, respectively. These signal peptides were removed to generate mature protein sequences for structural analysis. The mature chains were modeled *de novo* using AlphaFold2 (Jumper et al., 2021) implemented in ColabFold v1.6.1 (Mirdita et al., 2022) with the alphafold2_ptm model configuration. Multiple sequence alignments were generated via the MMseqs2 server (Mirdita et al., 2019). No experimental structural templates were incorporated into the modeling process. For each target, five independent structural models were generated, each with three recycling iterations during inference. Models were ranked by their mean predicted local distance difference test (pLDDT) score, and the top-ranked model, selected without post-hoc Amber energy minimization, was used for all downstream analyses. Model confidence was rigorously evaluated using three complementary metrics: pLDDT (per-residue confidence), predicted template modeling (pTM) score (global fold confidence), and predicted aligned error (PAE) (inter-residue alignment uncertainty). Stereochemical quality was assessed using MolProbity v4.5.2 (Williams et al., 2018) after hydrogen addition, and secondary structure elements were assigned using DSSP (Kabsch and Sander, 1983). Disulfide bonds were identified based on Sγ–Sγ interatomic distances ≤ 2.5 Å (Wong and Hogg, 2010). All residue numbering herein refers exclusively to the mature polypeptide chains.

Structural homologs were identified by querying the PDB100 database using Foldseek in 3Di+AA mode (van Kempen et al., 2024). From the resulting alignments, we extracted sequence identity, E-value, TM-score, and root-mean-square deviation (RMSD). Following established criteria (Xu and Zhang, 2010), a TM-score > 0.5 was adopted as the threshold for significant fold similarity. To contextualize predicted ligand-binding cavities relative to experimentally determined sites, the Obp1 model was structurally superimposed onto the crystal structure of *An*. *gambiae* AgamObp1 (PDB ID: 2ERB) (Wogulis et al., 2006) and the Obp13 model was aligned to *An*. *gambiae* Obp20 (PDB ID: 4F7F) (Ziemba et al., 2013). Both used Foldseek-generated alignments (van Kempen et al., 2024). Crystallographic ligands were mapped onto the respective models via rigid-body superposition, and all model residues with at least one atom within 5 Å of each ligand’s centroid were annotated.

To evaluate the ligand-binding potential of the predicted cavities, molecular docking was performed for indole (PubChem CID: 798) and skatole (3-methylindole; PubChem CID: 6736) against the validated Obp1 and Obp13 models. Receptor and ligand structures were prepared in PDBQT format using Open Babel v3.2.0 (O’Boyle et al., 2011) with polar hydrogens added at pH 7.4. Three-dimensional ligand conformers were generated *in silico*, and given the absence of rotatable bonds (as defined by AutoDock Vina), both ligands were treated as rigid aromatic scaffolds. Candidate binding pockets were identified via blind docking using CB-Dock2 (Liu et al., 2022), which integrates curvature-based cavity detection with integrated docking scoring. For each protein, identical search spaces were employed for both ligands to ensure unbiased comparative sampling across the same cavity region. CB-Dock2 automatically sized the docking boxes to fully enclose the top-ranked predicted cavity: a 16 × 16 × 16 Å grid centered at (4, −3, 2) for Obp1, and a 24 × 16 × 24 Å grid centered at (3, 5, −1) for Obp13. Consequently, docking scores were interpreted strictly within-protein (i.e., indole vs. skatole for Obp1; indole vs. skatole for Obp13), not across proteins. Docking simulations used an exhaustiveness parameter of 32 to improve conformational sampling, and the 20 highest-scoring poses per protein-ligand complex were retained. Poses were ranked using the AutoDock Vina empirical scoring function and reported as binding affinities (kcal mol^−1^) (Eberhardt et al., 2021). These scores served as quantitative indicators of ligand accommodation feasibility. The top-scoring pose from each complex was selected for structural interpretation. Final complexes were converted from PDBQT to PDB format using Open Babel and visualized in UCSF ChimeraX v1.2.7 (Pettersen et al., 2021). Residue-ligand proximity was quantified using the ChimeraX Contacts tool, defining interacting residues as those with any atom within 5 Å of the bound ligand.

## Results

### Oviposition preference for skatole

To determine whether gravid *An. stephensi* females preferentially oviposit in skatole-containing water, we conducted a two-choice oviposition assay with DI water (control) and 0.1 μM skatole-containing water. OAIs are presented in **Figure 1A**. Gravid females randomly laid eggs in the two DI water cups, with a mean OAI of -0.014 ± 0.147 (mean ± SE); no preference was detected (One-sample t-test, n = 8, *t =* 0.094*, p* = 0.928). In contrast, they showed a significant oviposition preference for the skatole cup (mean OAI = 0.487 ± 0.069), supported by a one-sample t-test (n= 8, *t* = 7.081, *p* = 0.0002). Welch’s t-test confirmed that OAIs were significantly higher in skatole replicates than in DI controls (Welch’s t-test, *t =* 4.600*, p* = 0.005), demonstrating a robust behavioral preference for skatole water.

### Antennae and maxillary palps are dispensable for skatole oviposition response

To assess whether the antennae and maxillary palps (AMP) contribute to skatole preference, we surgically ablated both appendages from gravid females at 48 h PBM and evaluated oviposition behavior at 72 h PBM. As shown in **Figure 1B**, AMP-ablated and AMP-intact gravid mosquitoes exhibited mean OAI of 0.6162 ± 0.058 and 0.394 ± 0.051, respectively. Both groups retained significant skatole preference (one-sample *t*-test, n = 6, ablated group: *t* = 10.610, *p* = 0.0001; intact group: *t* = 7.769, *p* = 0.0006). Notably, AMP-ablated mosquitoes displayed a stronger preference than the intact mosquitoes, with higher mean OAI values (Welch’s t-test, *t =* 2.889, *p* = 0.016), indicating that antennae and maxillary palps are not required for skatole-guided oviposition in this context.

### Obp13 *knockdown abolished skatole preference*

Given the high transcript abundance of *Obp13* in the legs of *An. stephensi* (Agbetsi and Xu, 2026), we tested whether *Obp13* contributes to skatole sensing in oviposition behavior. *Obp13* dsRNA was injected into the hemocoel to trigger RNA interference (RNAi)-mediated *Obp13* silencing. Quantitative RT-PCR showed that dsObp13 reduced *Obp13* transcript abundance by approximately 3-fold in both head and leg RNA samples compared to the dsGFP control, while *Obp1* expression was unaffected (**Figure S2**). In oviposition assays (**Figure 1C**), dsGFP-treated females retained skatole preference (OAI = 0.607 ± 0.060; one-sample *t-* test, n = 6; *t* = 10.140; *p* = 0.0002). Conversely, dsObp13 treatment abolished the skatole preference (OAI = -0.137 ± 0.141; one-sample *t-* test, n = 6, *t* = 0.967, *p* = 0.378). The mean OAIs in dsGFP mosquitoes were significantly higher than in dsOpb13 mosquitoes (Welch’s *t*-test, t = 4.847, p = 0.002), indicating that *Obp13* is required for skatole preference. We further examined whether *Obp13* in antennae and palps is required for skatole preference in this context. We ablated AMP in dsRNA-treated gravid mosquitoes and tested OAI. As shown in **Figure 1D**, AMP-ablated dsObp13 mosquitoes showed the loss of skatole preference as in **Figure 1C** (OAI = -0.061 ± 0.210, one-sample *t-* test, n = 6; *t =* 0.289; *p* = 0.784); AMP-ablated dsGFP mosquitoes maintained skatole preference despite the absence of AMP (OAI = 0.584 ± 0.139; one-sample *t-* test, n = 6, *t =* 4.208; *p* = 0.0084). Welch’s t-test supports an OAI difference between the two groups (*t =* 4.558*, p* = 0.032). We concluded that *Obp13* in the antennae and maxillary palps is dispensable for skatole preference.

### Predicted structures of Obp1 and Obp13

We modeled *An. stephensi* Obp1 and Obp13 proteins to assess their structural capacity to bind indole and skatole. As shown in **Figure 2A, 2D**, both proteins possess all 6 α-helical folds as classic insect Obps, stabilized by three disulfide bonds in the C1–C3, C2–C5, C4–C6 pattern (Cys24–Cys55, Cys51–Cys102, Cys93–Cys111 in Obp1; Cys21–Cys52, Cys48–Cys104, Cys95– Cys113 in Obp13). Foldseek searches returned 67 and 66 structural matches for Obp1 and Obp13, respectively. The top matches for Obp1 were mosquito Obp1 orthologs, i.e., *An. gambiae* Obp1/2ERB (PDB ID) (Wogulis et al., 2006), *Cx. quinquefasciatus* Obp1/3OGN (Mao et al., 2010) and Obp1/2L2C, and *Ae. aegypti* Obp1/3K1E (Leite et al., 2009). Superposition of the Obp1 model onto Obp1/2ERB yielded a high TM-score of 0.97 and a low Cα RMSD of 0.81 Å (**Figure S3A**), confirming structural fidelity. Moreover, all three disulfide-bond pairings in the model matched those observed in the crystal structures of 2ERB and 3OGN. In contrast, although Obp13 retains the canonical Obp fold, its overall structure diverges significantly from known crystallized OBPs; no orthologous Obp13 structures have been solved to date. The closest structural match was *An. gambiae* Obp20/4F7F (Ziemba et al., 2013), with which Obp13 aligned over residues 3 - 117 at only 21.6% sequence identity, a TM-score of 0.62, and a Cα RMSD of 3.89 Å (**Figure S3B**), indicating moderate global similarity but substantial local divergence.

**Figure 2.**
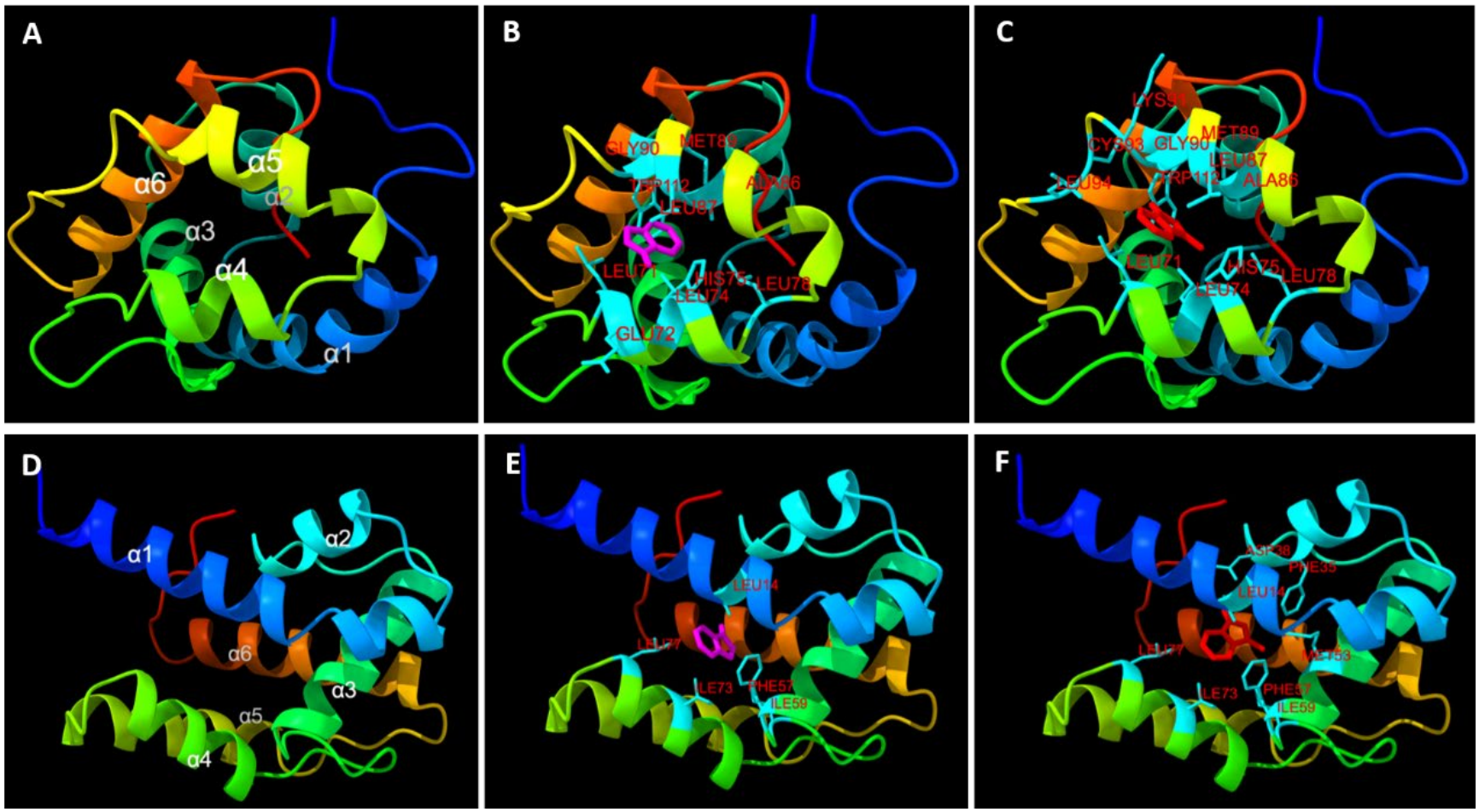
Predicted structural diagrams of *An. stephensi* Obp1 and Obp13 with molecular docking of indole and skatole. (A) Obp1 structure. (B) Obp1 docking pose of indole (magenta) with a binding energy of -5.63 kcal mol^−1^. (C) Obp1 docking pose of skatole (red) with a binding energy of -5.95 kcal mol^−1^. (D) Obp13 structure. (E) Obp13 docking pose of indole (magenta) with a binding energy of −4.74 kcal mol^−1^. (F) Obp13 docking pose of skatole (red), with a binding free energy of −5.18 kcal mol^−1^.

### Docking of indole and skatole

In Obp1, both indole and skatole docked preferentially into the same well-defined hydrophobic cavity. The top-scoring indole pose (binding free energy = −5.63 kcal mol^−1^) made van der Waals or polar contacts with ten residues: Leu71, Glu72, Leu74, His75, Leu78, Ala86, Leu87, Met89, Gly90, and Trp112 In Obp1, both indole and skatole dock into the same hydrophobic cavity. The top-ranked indole pose (−5.63 kcal mol^−1^) contacted 10 residues (Leu71, Glu72, Leu74, His75, Leu78, Ala86, Leu87, Met89, Gly90, and Trp112), with the top three poses lying within 1.45 Å of each other (**Figure 2 B, Table S1**). The three highest-ranking poses clustered tightly, with pairwise Cα RMSDs ≤ 1.45 Å. Notably, Trp112 engaged in favorable π–π stacking with the indole ring, while His75 was positioned to accept a hydrogen bond from the indole N–H group. The top-scoring skatole pose (−5.95 kcal mol^−1^) contacted twelve residues, nine shared with indole (Leu71, Leu74, His75, Leu78, Ala86, Leu87, Met89, Gly90, Trp112) plus Lys91, Cys93, and Leu94, with the five best poses exhibiting Cα RMSDs ≤ 1.62 Å (**Figure 2B, 2C, Table S1**). Critically, Cys93, disulfide-bonded to Cys111, forms part of the cavity wall, reinforcing its structural integrity. This cavity aligns spatially and topologically with the ligand-binding site resolved in Obp1/2ERB and Obp1/3OGN. Of the thirteen residues contacting either ligand, eleven (excluding Glu72 and Cys93) lie within 5 Å of polyethylene glycol (PEG) in *An. gambiae* Obp1/2ERB and mosquito oviposition pheromone (MOP) in *Cx. quinquefasciatus* Obp1/3OGN, supporting functional conservation of this binding pocket. Although no experimental structure of Obp1 bound to indole or skatole exists, the convergence of docking poses, residue-level conservation, and structural alignment with ligand-bound orthologs strongly supports the physiological relevance of this cavity for small aromatic ligand recognition.

In Obp13, both ligands were docked into the highest-ranked cavity predicted by CB-Dock2 (**Figure 2E, 2F; Table S1**). The top-scoring skatole pose (−5.18 kcal mol^−1^) occupied the canonical Obp pocket, lined by Leu14, Phe35, Asp38, Met53, Phe57, Ile59, Ile73, and Leu77 (**Figure 2F**). Phe35 and Phe57 bracketed the aromatic ring symmetrically, while Met53 accommodated the 3-methyl substituent unique to skatole, suggesting steric complementarity underlying ligand selectivity. Fourteen of the twenty skatole poses fell within 4 Å of the top pose, indicating robust sampling convergence. Indole also sampled this same pocket: ten of its twenty poses lay within 4 Å of the top skatole pose, and the closest indole pose overlapped it with a Cα RMSD of just 0.25 Å. Its best pose exhibited a binding free energy of −4.73 kcal mol^−1^ and involved contacts with Leu14, Phe57, Ile59, Ile73, and Leu77 (**Figure 2E**). Thus, both ligands engage the same predicted binding cavity, with skatole forming more extensive and energetically favorable interactions, reflected in its higher predicted binding affinity and structural compatibility.

## Discussion

Oviposition cue detection is a pivotal determinant of habitat selection in gravid mosquitoes. Previous studies have identified skatole as an oviposition attractant for *Cx quinquefasciatus* (Millar et al., 1992;Mboera et al., 2000) and *Ae. albopictus* mosquitoes (Allan and Kline, 1995), whereas gravid *An. gambiae* actively avoid skatole water (Eneh et al., 2016). To resolve whether this behavioral dichotomy extends to *An. stephensi*, we conducted two choice oviposition preference assays. Our results demonstrate that the gravid *An. stephensi* shows a statistically significant preference for skatole at 0.1 µM (**Figure 1A**). Intriguingly, surgical ablation of the antennae and maxillary palps (AMP) did not impair skatole preference (**Figure 1B**), indicating that skatole detection does not depend on these canonical olfactory appendages. This finding aligns with our prior report showing that indole preference in gravid *An. stephensi* is likewise AMP-independent (Agbetsi and Xu, 2026).

Odorant-binding proteins function as soluble carriers that shuttle volatile odorants to cognate odorant receptors (Rihani et al., 2021). However, the specific Obp mediating skatole detection in *Anopheles* mosquitoes remains uncharacterized. We previously reported that *Obp13* is highly expressed in the legs of *An. stephensi* (Agbetsi and Xu, 2026). To assess its role in skatole-driven oviposition, we performed dsRNA-mediated RNAi to silence *Obp13*. *Obp13* knockdown abolished skatole preference in gravid females (**Figure 1C**), whereas control mosquitoes treated with dsGFP retained skatole preference, even following AMP ablation (**Figure 1D**). These data collectively establish that Obp13 is necessary for skatole preference, whereas AMP are dispensable. Thus, non-AMP sensory structures, potentially including leg-associated chemosensilla, mediate this behavior.

To directly test leg involvement, we attempted tarsal ablation. However, tarsi-deficient mosquitoes failed to maintain stable surface contact post-ablation and died within 2 hours, precluding behavioral assessment. Consequently, tarsal ablation is not viable for functional interrogation of leg-mediated skatole sensing. Given the leg-enriched expression of *Obp13*, future work should characterize: (i) electrophysiological responses of leg sensilla to indolic compounds and other oviposition-related odorants; (ii) spatial distribution and structural organization of olfactory and gustatory sensory neurons in leg sensilla; and (iii) expression profiles of chemosensory genes, including Obp, Or, Gr, and Ir family members, in leg tissues.

To probe the molecular basis of *Obp13*-skatole interaction, we predicted the 3D structures of Obp1 and Obp13 using AlphaFold2 and performed molecular docking simulations with indole and skatole. Both structural and docking analyses recognized the conserved α-helical fold typical of insect Obps and satisfied rigorous structural quality metrics (e.g., pLDDT > 90, PAE < 5 Å). Docking revealed that Obp13 accommodates both ligands within a predominantly hydrophobic binding cavity, lined by residues such as Phe42, Leu55, Val78, and Ile91; polar residues, including Tyr38 and Asn74, were positioned to form hydrogen bonds or dipole-dipole interactions with the ligand heteroatoms. These computational predictions support a plausible mechanism for Obp13-dependent recognition of indolic oviposition cues and justify targeted experimental validation, particularly quantitative binding assays (e.g., fluorescence quenching, ITC) to determine ligand affinity and specificity. Further structural studies, including co-crystallization of Obp13 with skatole, and functional assays testing whether Obp13 delivers skatole to its putative receptor (e.g., Or10) in olfactory neurons will be essential to mechanistically link Obp13 to downstream signal transduction.

Collectively, our findings identify Obp13 as a critical, non-redundant mediator of skatole-induced oviposition preference in gravid *An. stephensi*. The persistence of this behavior after AMP removal challenges the long-held assumption that mosquito oviposition cue detection relies on the antennae and maxillary palps, the canonical olfactory appendages. Together with recent evidence of widespread receptor co-expression and noncanonical sensory architecture in *Ae. aegypti* (Herre et al., 2022), as well as our earlier work on indole sensing (Agbetsi and Xu, 2026), these results support a model in which oviposition-related chemosensation is distributed across multiple anatomical sites, potentially conferring robustness and functional redundancy. Future studies must determine whether leg-associated sensory structures constitute the primary site of Obp13-dependent skatole detection, or whether Obp13 acts in concert with other tissue-specific factors across multiple peripheral compartments.

## Acknowledgments

The authors thank Jason Pitts and Joshwa Raji at Baylor University and Jacob Jaszczak at New Mexico State University for their valuable input during the study.

## Research Ethics

The mouse protocol was approved by the NMSU Institutional Animal Care and Use Committee.

## Author contributions

JX: Conceptualization; Data curation; Formal analysis; Investigation; Methodology; Project administration; Resources; Supervision; Validation; Visualization; Writing - review & editing. JA: Conceptualization; Formal analysis; Investigation; Methodology; Writing - original draft; SW: Formal analysis; Investigation.

## Data availability

This article has no additional data.

---

**Figure S1.**
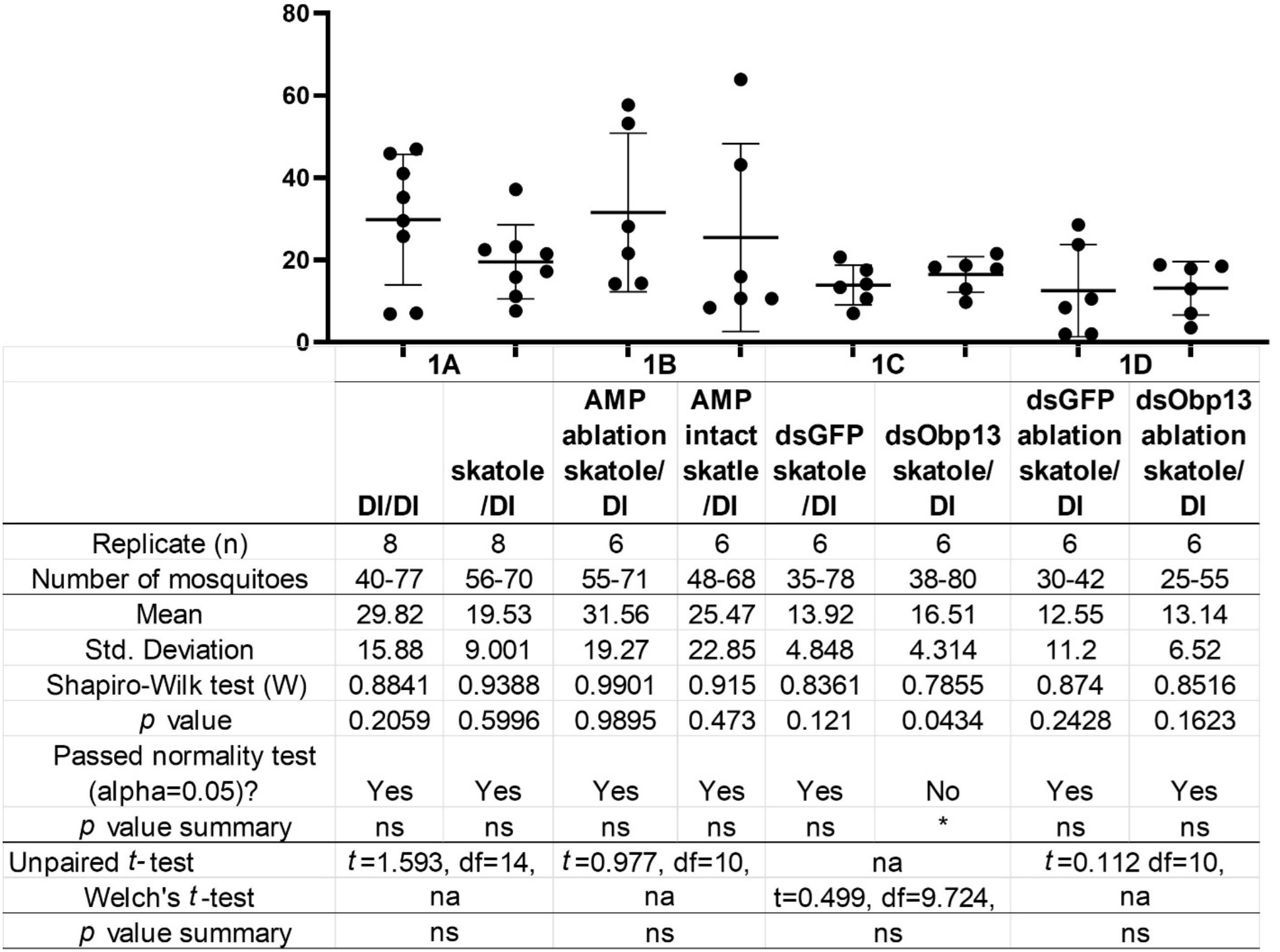
Average eggs laid per mosquito in oviposition assays. Mean ± SD is displayed. In these 8 OAI assays, egg numbers are normally distributed except for dsObp13 in Fig. 1C. An unpaired *t*-test detected no differences in average egg counts per mosquito within pairs in Fig. 1A, 1B, and 1D. Welch’s *t*-test detected no differences within the pair in Fig. 1C. The data show that the number of eggs is statistically appropriate for OAI calculation.

**Figure S2.**
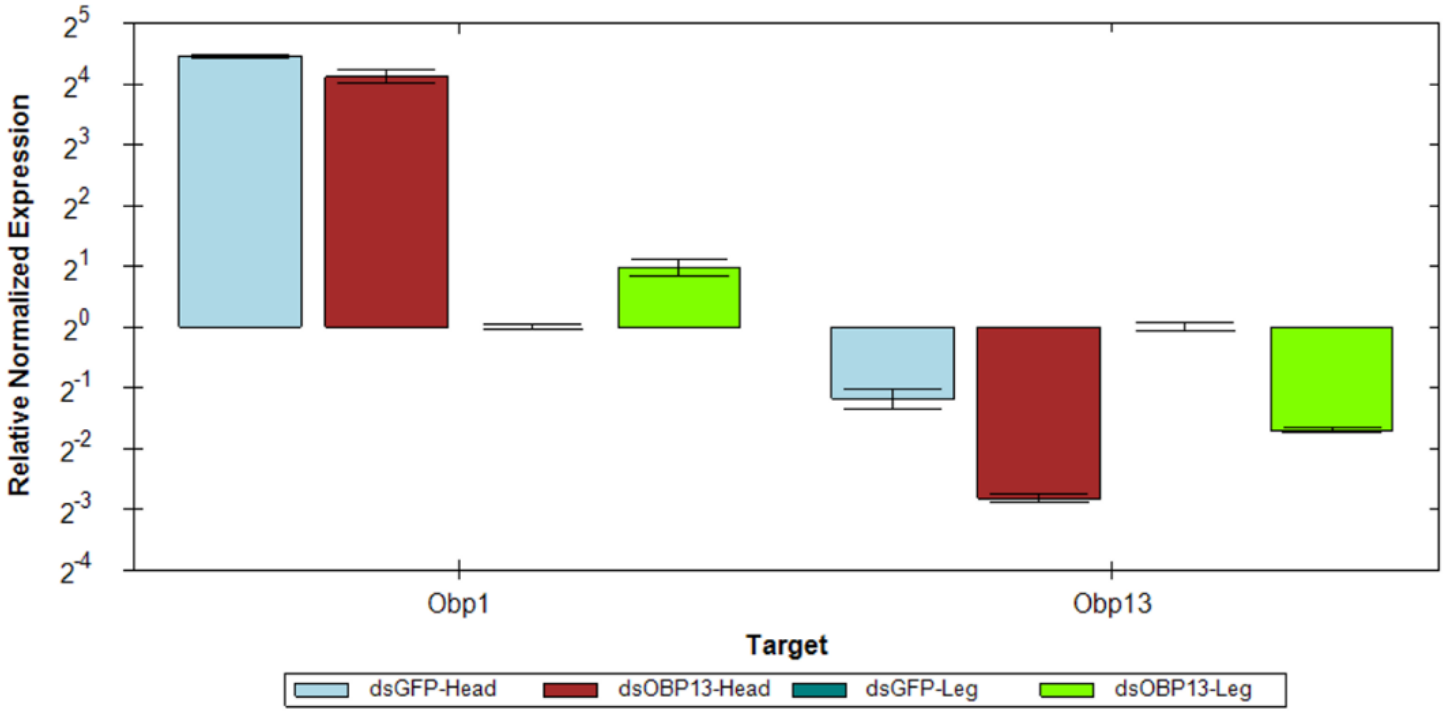
Validation of *Obp13* knockdown efficiency in head and leg tissues. Relative normalized gene expression levels of *Obp1* and *Obp13* in head and leg tissues following treatment with dsGFP and dsObp13, respectively. In both tissue types, dsObp13 treatment substantially reduced *Obp13* expression levels to ∼ 30% of the expression level in the dsGFP control. Expression of the non-target gene *Obp1* remained unaltered in treated mosquito heads and legs. Data from one of the three replicates was presented. The error bars represent standard deviation for replicate wells.

**Figure S3.**
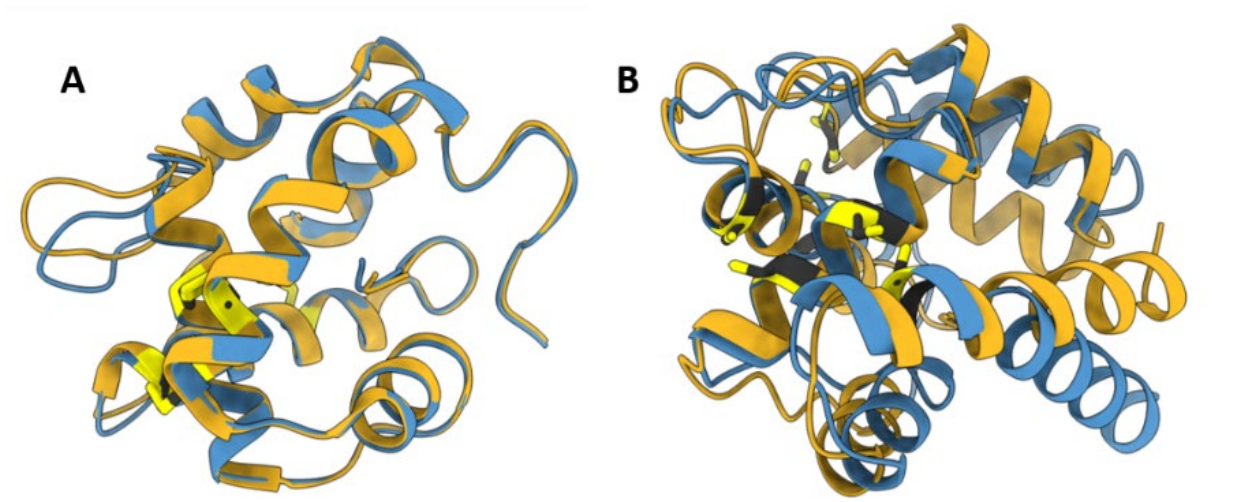
Structural comparison of predicted *An. stephensi* Obp1 and Obp13 superimposed on crystallographically characterized Obps. (**A**) *A.stephensi* Obp1(blue) on AgamObp1/2ERB (gold), TM-score = [0.97]; RMSD = [0.81] Å, 95.1% sequence identity (**B**) *An.stephensi* Obp13 (blue) on AgamObp20/4F7F (gold), TM-score = 0.62; RMSD = 4.07 Å; 21.6% sequence identity.

**Table S1.**
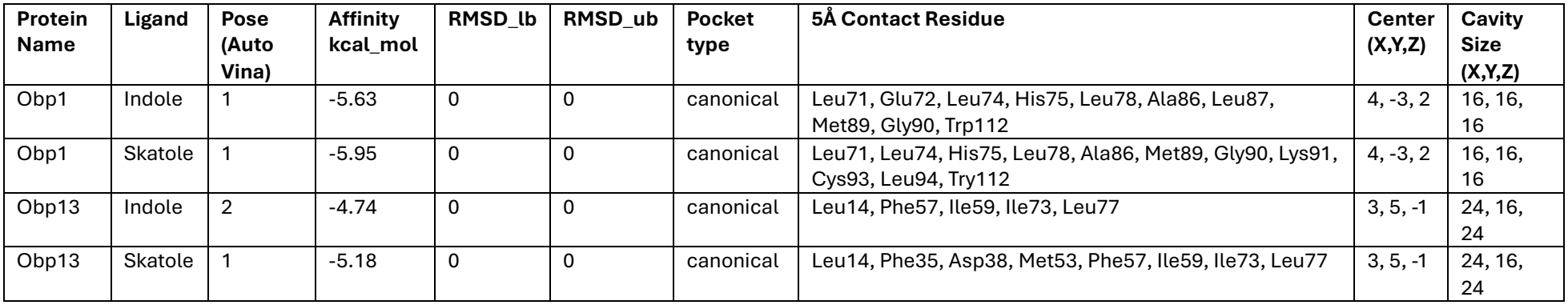
Predicted ligand accommodation of Obp1 and Obp13.

| **Protein Name** | **Ligand** | **Pose (Auto Vina)** | **Affinity kcal_mol** | **RMSD_lb** | **RMSD_ub** | **Pocket type** | **5Å Contact Residue** | **Center (X,Y,Z)** | **Cavity Size (X,Y,Z)** |
|---|---|---|---|---|---|---|---|---|---|
| Obp1 | Indole | 1 | -5.63 | 0 | 0 | canonical | Leu71, Glu72, Leu74, His75, Leu78, Ala86, Leu87, Met89, Gly90, Trp112 | 4, -3, 2 | 16, 16, 16 |
| Obp1 | Skatole | 1 | -5.95 | 0 | 0 | canonical | Leu71, Leu74, His75, Leu78, Ala86, Met89, Gly90, Lys91, Cys93, Leu94, Try112 | 4, -3, 2 | 16, 16, 16 |
| Obp13 | Indole | 2 | -4.74 | 0 | 0 | canonical | Leu14, Phe57, Ile59, Ile73, Leu77 | 3, 5, -1 | 24, 16, 24 |
| Obp13 | Skatole | 1 | -5.18 | 0 | 0 | canonical | Leu14, Phe35, Asp38, Met53, Phe57, Ile59, Ile73, Leu77 | 3, 5, -1 | 24, 16, 24 |

