## Supplementary material for "Skatole-guided oviposition in gravid *Anopheles stephensi* requires Obp13 but not the antennae and maxillary palps": Figure S1

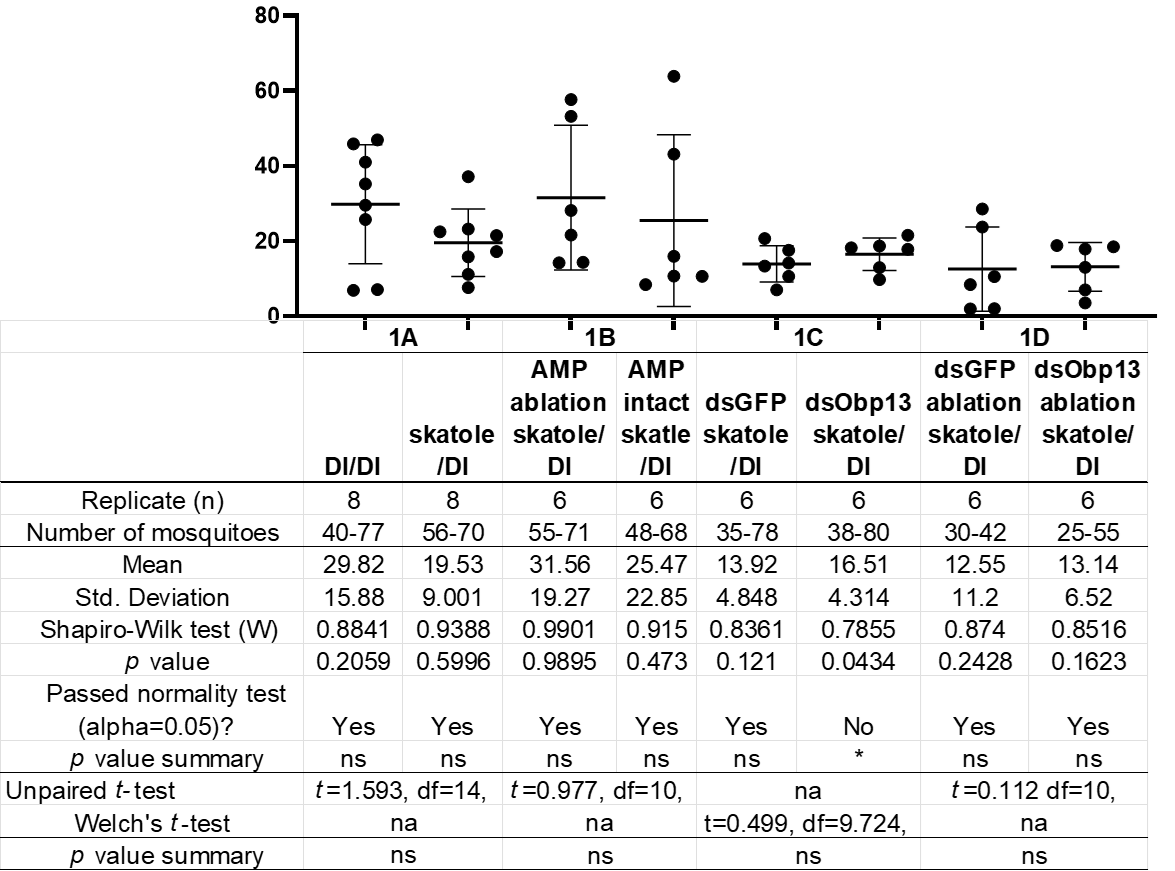

**Figure S1. Comparison of eggs laid per mosquito in oviposition assays.** The plot shows the average eggs per female (Mean ± SD) in each OAI assay in Fig. 1A-1D. The table presents statistics for normality tests and pairwise comparisons of egg counts. Egg numbers are normally distributed except for dsObp13 in Fig. 1C. An unpaired t-test found no differences in average egg counts within pairs in Fig. 1A, 1B, and 1D. Welch’s *t*-test found no differences within pairs in Fig. 1C. The data show that egg counts are statistically appropriate for OAI comparison within pairs.
