## Supplementary material for "Skatole-guided oviposition in gravid *Anopheles stephensi* requires Obp13 but not the antennae and maxillary palps": Figure S2

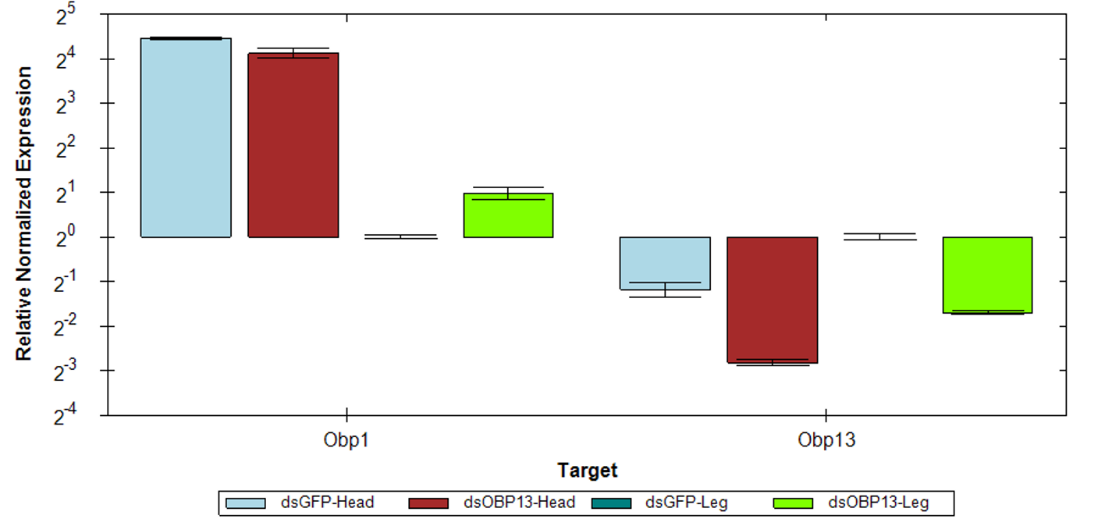

**Figure S2. Validation of *Obp13* knockdown efficiency in head and leg tissues.**

Relative normalized gene expression levels of *Obp1* and *Obp13* in head and leg tissues following treatment with

dsGFP and dsObp13, respectively. In both tissue types, dsObp13 treatment substantially reduced *Obp13* expression

levels to ~ 30% of the expression level in the dsGFP control. Expression of the non-target gene *Obp1* remained

unaltered in treated mosquito heads and legs. Data from one of the three replicates was presented. The error bars

represent the standard deviation for replicate wells.
