## Supplementary material for "Skatole-guided oviposition in gravid *Anopheles stephensi* requires Obp13 but not the antennae and maxillary palps": Figure S3

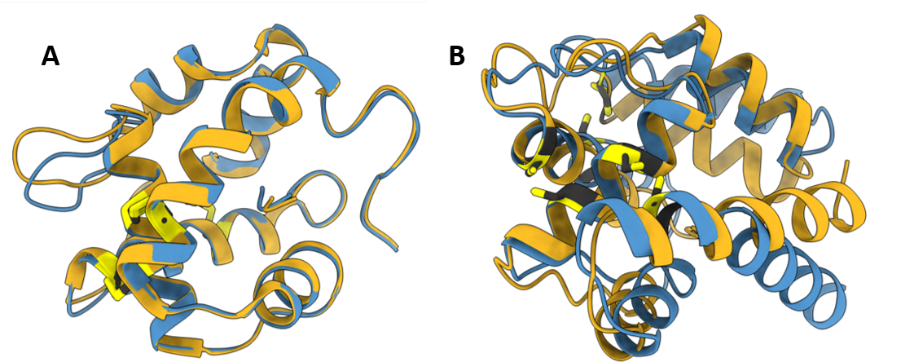

**Figure S3.** **Structural comparison of predicted *An. stephensi* Obp1 and Obp13 superimposed on crystallographically characterized Obps.**

(**A**) *A.stephensi* Obp1(blue) on AgamObp1/2ERB (gold), TM-score = [0.97]; RMSD = [0.81] Å, 95.1% sequence identity (**B**) *An.stephensi* Obp13 (blue) on AgamObp20/4F7F (gold), TM-score = 0.62; RMSD = 4.07 Å; 21.6% sequence identity.
